# Adult-onset Purkinje cell degeneration drives progressive ataxia, tremor, and dystonia with regional vulnerability in mice

**DOI:** 10.64898/2026.12.07.772019

**Authors:** Sarah G. Donofrio, Amanda M. Brown, Linda H. Kim, Lita Duraine, Tao Lin, Cheryl Brandenburg, Jeffrey M. Yau, Roy V. Sillitoe

**Affiliations:** Department of Pathology and Immunology, Baylor College of Medicine; Department of Neuroscience, Baylor College of Medicine; Department of Pediatrics, Baylor College of Medicine; Cerebellum Science Center, Duncan NRI at Texas Children’s Hospital; Jan and Dan Duncan Neurological Research Institute, Texas Children’s Hospital, 1250 Moursund Street, Suite 1325, Houston, Texas, 77030

**Keywords:** Purkinje cells, degeneration, mouse, ataxia, tremor, dystonia, cerebellum

## Abstract

Damage to the cerebellum and disruption of the cerebellar circuit results in severe motor conditions including ataxia, tremor, and dystonia. These disorders can be comorbid, all arising in one individual or in different combinations, with the presentation of motor symptoms evolving as the disease progresses. Cerebellar Purkinje cell loss has been observed in progressive movement disorders, although only some Purkinje cells are affected, making it unclear how functional output is altered. Here, we tested the impact of adult-onset Purkinje cell neurodegeneration on the inception of motor disease using a pharmacogenetic mouse model to target cell death. We found that adult-onset Purkinje cell loss initiates complex and dynamic motor dysfunction that includes ataxia, tremor, and dystonia. Over time, as mice display distinct motor impairments, different regional profiles of Purkinje cell degeneration emerge despite the global expression of the genetic lesioning approach. At the functional level, we found that Purkinje cell degeneration induces abnormal firing in the downstream cerebellar nuclei. These data show that adult-onset Purkinje cell loss causes ataxia, tremor, and dystonia and that progressive cerebellar impairments are associated with unique distributions of cell loss and abnormal cerebellar nuclei spike activity.

## INTRODUCTION

The cerebellum controls motor coordination, balance, posture, and muscle tone. Accordingly, cerebellar insults can result in movement disorders such as ataxia, a disorder of motor coordination that includes deficits associated with oculomotor control, balance, gait, and limb movement; tremor, a disorder characterized by involuntary rhythmic shaking; and dystonia, a disorder of abnormal postures and movement. Ataxia, tremor, and dystonia can all occur in neurodegenerative diseases and cases of tumors, trauma, or stroke that affect the cerebellum^1–7^. Although classified as distinct movement disorders, symptoms of ataxia, tremor, and dystonia are often comorbid in the context of neurodegeneration^8–22^. For example, tremor and/or dystonia have been observed in 11 different types of spinocerebellar ataxia (SCA)^20^, and the prevalence of tremor in SCA2 patients can be as high as 66%^22^. Similarly, ataxic gait and dystonic postures are common in essential tremor, prompting the proposal of a new classification that highlights this clinical heterogeneity^23^. However, the concurrent neurodegeneration that is commonly associated with these abnormal movements and symptoms is complex. The limitations of acquiring adequate postmortem tissue have caused the pathogenesis of movement disorders, particularly in the context of the spatiotemporal features of neurodegeneration, to remain elusive.

Cerebellar Purkinje cell loss represents a promising target for understanding the pathogenesis of ataxia, tremor, and dystonia. Purkinje cell degeneration is the central pathological hallmark among the more than 40 identified cerebellar ataxias^1,2^, and a number of studies have found Purkinje cell loss in patients with tremor or dystonia^24–29^. However, the significance of Purkinje cell loss in tremor pathogenesis remains a subject of controversy^24,30–46^, and Purkinje cell loss is relatively underexplored in dystonia. The cerebellum is involved in dystonia^7,47^, but postmortem cerebellar tissue samples are rare, and neuronal loss is rarely quantified^48^. Therefore, while Purkinje cell loss is recognized as a key component of ataxia, the full significance of Purkinje cell loss in promoting the pathophysiology of tremor and dystonia is unknown. Specifically, whether Purkinje cell loss can drive the symptoms associated with each of these disorders – and if so, how – is unclear.

Although widespread cellular-level pathological changes can be difficult to appreciate in the human cerebellum because of its size and complex foliation, Purkinje cell pathology is a common feature in rodent models of ataxia, tremor, and dystonia^49^. Purkinje cell degeneration, which includes morphological changes such as axonal swellings and abnormally shaped dendritic arbors, and Purkinje cell death occur in many models of ataxia^50^ and several models of tremor^51^. Purkinje cell pathology is more subtle in rodent models of dystonia, though Purkinje cell loss has been observed in the dystonic *leaner* mouse, and Purkinje cells in the dystonic *tottering* mouse have axonal swellings and small somata^52^. In addition, *Dyt1* knock-in mice have altered Purkinje cell dendritic morphology^53^. Even transient alterations in Purkinje cell morphology could have lasting effects on motor behavior. Purkinje cells in the dystonic *Ptf1a^Cre^;Vglut2^fx/f^*^x^ mouse have a reduced dendritic arbor and thinner molecular layer during early postnatal days. These mice have lifelong severe dystonia despite arborization and molecular layer thickness normalizing by postnatal day 14^54^. Similarly, Purkinje cells in the *Car8^wd/wd^* mouse, which experiences a lifetime of ataxia, dystonia, and tremor, are also transiently restricted in development. *Car8^wd/wd^* Purkinje cells reach maturation around postnatal day 15^55,56^, though the phenotype becomes more severe as the mice age^57^. However, in many rodent models that do have Purkinje cell loss, the degeneration occurs in a precise, spatially-restricted manner that reflects the underlying topographic organization of the cerebellum^58^. While the severity and localization of Purkinje cell pathology may influence the presence and presentation of motor dysfunction^59–61^, how regional Purkinje cell morphological changes and loss impact specific behaviors remains unknown.

We used a pharmacogenetic model, the *PCP2^Cre^;ROSA26^lsl-DTR^* mouse, to induce adult-onset, Purkinje cell-specific degeneration. This model allows investigation of the effects of Purkinje cell degeneration on anatomy, circuit function, and behavior with important experimental precision. The first postnatal month is a critical period for mouse cerebellar development^62^. Importantly, many existing models of Purkinje cell degeneration show cell loss beginning during cerebellar development and therefore cannot disentangle the effects of degeneration from the effects of altered cerebellar development. The *PCP2^Cre^;ROSA26^lsl-DTR^* mouse allows induction of Purkinje cell loss after this window, creating the opportunity to separate degenerative processes from developmental neuroplasticity. Additionally, this model ensures that only one cerebellar cell type, Purkinje cells, is induced to degenerate and therefore any following effects are due to the initial insult of that cell type’s destruction. Finally, the pharmacogenetic nature of this model allows the study of time points relative to a known initiation of cell loss. Using this model, we tested the effects of adult-onset Purkinje cell death on cerebellar motor behavior, anatomy, and physiology.

## RESULTS

### The *PCP2^Cre^;ROSA26^lsl-DTR^* model enables temporal control over Purkinje cell-specific neurodegeneration

Previous work has shown that cell-specific ablation can be induced by administering diphtheria toxin to mice with a Cre-inducible diphtheria toxin receptor (*DTR*) transgene driven by a cell-specific promoter^63–66^. In humans, diphtheria toxin binds to DTR, also known as heparin-binding EGF-like growth factor (HB-EGF), on the cell surface and is endocytosed. Once inside the cell, diphtheria toxin inactivates chain elongation factor 2 (EF-2), inhibiting protein synthesis and killing the cell^67^. Unlike humans, mice are resistant to diphtheria toxin because differences in the amino acids that comprise mouse HB-EGF render it unable to bind to diphtheria toxin^68^. Therefore, only mice that express both Cre and simian DTR have cells that are susceptible to cell death upon the administration of diphtheria toxin. In the *PCP2^Cre^;ROSA26^lsl-DTR^* mouse, *Cre* expression is driven by the *PCP2* promoter, which is solely expressed in Purkinje cells^69^ and retinal bipolar neurons^70^. *PCP2^Cre^* is also known as *L7^Cre^*. The *PCP2* promoter is expressed uniformly in Purkinje cells by adulthood^71^, and in turn drives the expression of simian *DTR*.

In our study, we used *PCP2^Cre^;ROSA26^lsl-DTR^* mice injected with diphtheria toxin to induce Purkinje cell degeneration, while mice that expressed only *PCP2^Cre^* or only *ROSA26^lsl-DTR^* were injected with diphtheria toxin and used as controls (Fig. 1A). The control mice do not experience Purkinje cell loss upon the injection of diphtheria toxin because they do not express either *Cre* or simian *DTR* (Fig. 1A and B). In contrast, when *PCP2^Cre^;ROSA26^lsl-DTR^* mice are injected with the same dose of diphtheria toxin (25 ng/g body weight, List Labs), the toxin binds to DTR on the Purkinje cells and kills the cells (Fig. 1A and C). Immunostaining cerebellar tissue sections for calbindin, a Purkinje cell marker, revealed that the Purkinje cells of *ROSA26^lsl-DTR^* mice remained unaffected (Fig. 1B), whereas a large number of Purkinje cells had degenerated in the cerebella of *PCP2^Cre^;ROSA26^lsl-DTR^* mice (Fig. 1C).

**Figure 1:**
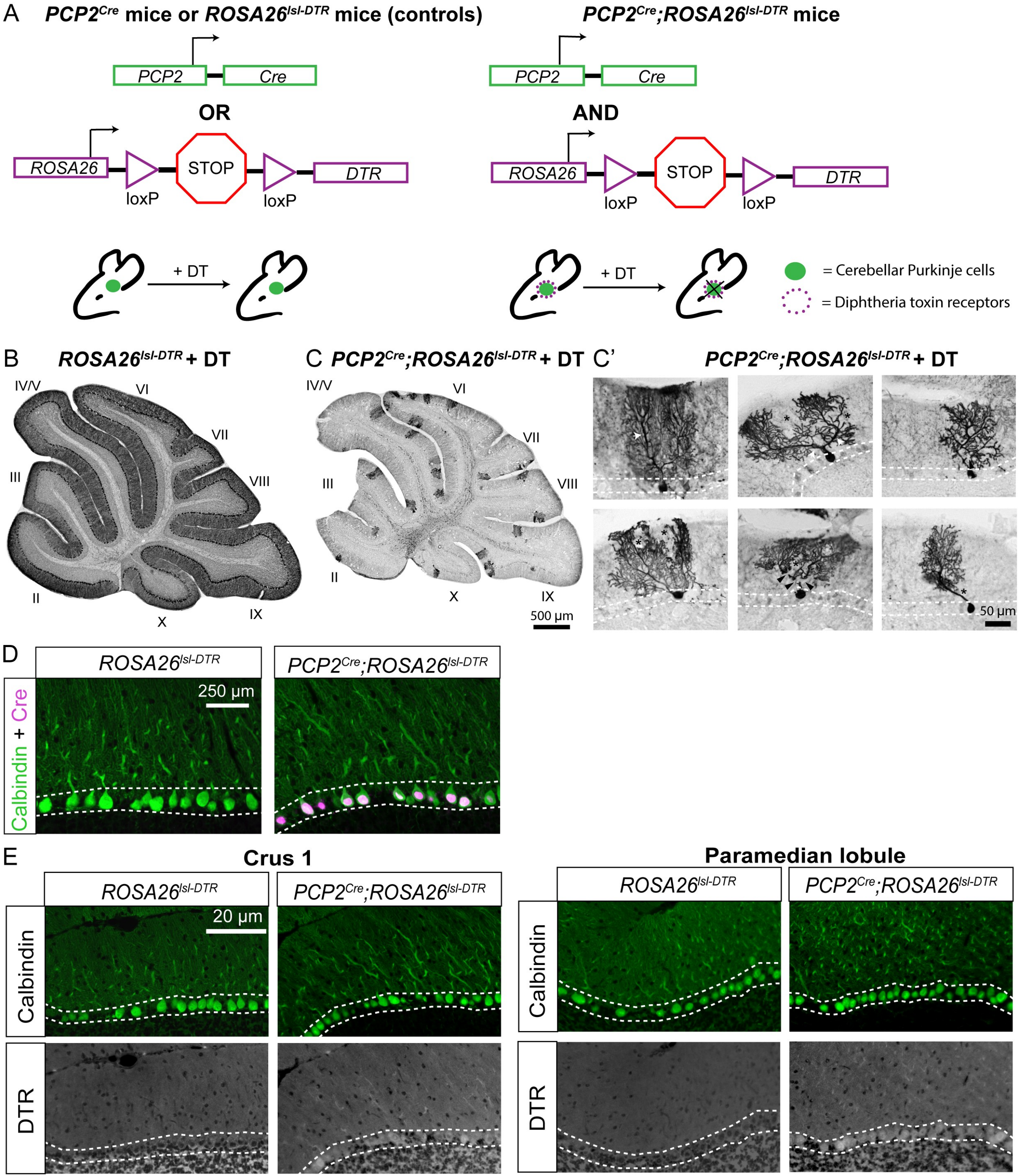
The *PCP2^Cre^;ROSA26^lsl-DTR^* mouse model enables acute, cell-specific Purkinje cell loss initiated by the systemic injection of diphtheria toxin. A) Schematics of transgenes in control mice (mice lacking either *Cre* or *DTR*) and mice with both *Cre* and *DTR* and how diphtheria toxin injection affects Purkinje cells in each genotype. B-C) Cerebellar tissue from a *ROSA26^lsl-DTR^* mouse injected with diphtheria toxin (B) and an *PCP2^Cre^;ROSA26^lsl-DTR^* mouse injected with diphtheria toxin (C), immunostained for calbindin. Scale bar = 500 μm. Cerebellar lobules are labeled with Roman numerals. C’) Degenerating Purkinje cells immunostained for calbindin. Scale bar = 50 μm. Asterisks indicate regions where dendrites have degenerated. White arrowheads indicate swollen dendrites. Black triangles indicate fractured dendrites. D) Purkinje cells from a *ROSA26^lsl-DTR^* mouse and an *PCP2^Cre^;ROSA26^lsl-DTR^* mouse. Calbindin labeling is green and Cre labeling is magenta. Scale bar = 250 μm. E) Purkinje cells in Crus I (left) and the paramedian lobule (right) from a *ROSA26^lsl-DTR^* mouse and an *PCP2^Cre^;ROSA26^lsl-DTR^* mouse. Dashed lines outline the Purkinje cell layer. Scale bar = 20 μm. *ROSA26^lsl-DTR^*: N = 3; *PCP2^Cre^;ROSA26^lsl-DTR^*: N = 3.

The surviving Purkinje cells in *PCP2^Cre^;ROSA26^lsl-DTR^* mice injected with diphtheria toxin had varied morphologies, the majority of which included abnormally structured dendritic arbors (Fig. 1C’). These Purkinje cells often had shrunken dendritic arbors, with patches missing from the distal branches, or primary dendrites denuded of branches. Thickened dendrites and axonal swellings were also observed, and in some cells, dendrites appeared fractured (Fig. 1C’). These findings suggest that even Purkinje cells that survived diphtheria toxin were undergoing degeneration.

We next sought to determine whether there were regional differences in Cre or DTR expression that could contribute to the survival of these Purkinje cells. We co-stained brain tissue from *ROSA26^lsl-DTR^* and *PCP2^Cre^;ROSA26^lsl-DTR^* mice to visualize the localization of Cre and DTR. As expected, Cre was expressed specifically and uniformly in Purkinje cells (Fig. 1D and Supplementary Fig. 1). Similarly, DTR was expressed in Purkinje cell somata in all lobules of the cerebellar cortex (Fig. 1E and Supplementary Fig. 1B), as has been demonstrated in a previous study^66^. These findings suggest that our genetic manipulation was not biased towards Purkinje cells in any particular lobule, establishing confidence that our model was Purkinje cell-specific and that any regionality of surviving cells was not caused by regional Cre or DTR expression.

We next used transmission electron microscopy (TEM) to look for subcellular signs of degeneration that may be associated with the loss of Purkinje cells. While cell loss was expected based on our immunohistochemistry experiments (Fig. 1), downregulation of calbindin expression, one of the most common methods of visualizing Purkinje cells, can occur prior to Purkinje cell loss in mice with neurodegenerative ataxia^39–41^. Therefore, the TEM confirmation of Purkinje cell loss in diphtheria toxin-injected *PCP2^Cre^;ROSA26^lsl-DTR^* mice (25 ng/g, List Labs) is a useful antibody-independent validation of Purkinje cell loss in this model. Purkinje cell somata are easily identified in TEM due to their relatively large size and predicable location within the Purkinje cell layer. A consistent monolayer of somata was present in control tissue (Fig. 2A). However, large gaps in the Purkinje cell layer were present in the *PCP2^Cre^;ROSA26^lsl-DTR^* animals (Fig. 2B), suggesting the loss of cells. We next evaluated the health of the remaining Purkinje cells. Control Purkinje cells contained round, light-colored nuclei, indicative of good cell health (Fig. 2A and A’). In contrast, the *PCP2^Cre^;ROSA26^lsl-DTR^* Purkinje cells had small and misshapen somata with dark, abnormally shaped nuclei, indicative of pyknosis and karyorrhexis (Fig. 2B and B’). Organelles in the Purkinje cells of mice with degeneration were less electron dense than controls, with swollen endoplasmic reticula and mitochondria with disintegrated cristae (Fig. 2C and D). These ultrastructural changes suggest that, although some Purkinje cells are present at the time of tissue collection in this model of Purkinje cell loss, these surviving cells are predicted to have undergone metabolic stress and substantial degenerative changes that may contribute to ongoing dysfunction or foreshadow eventual cell loss.

**Figure 2:**
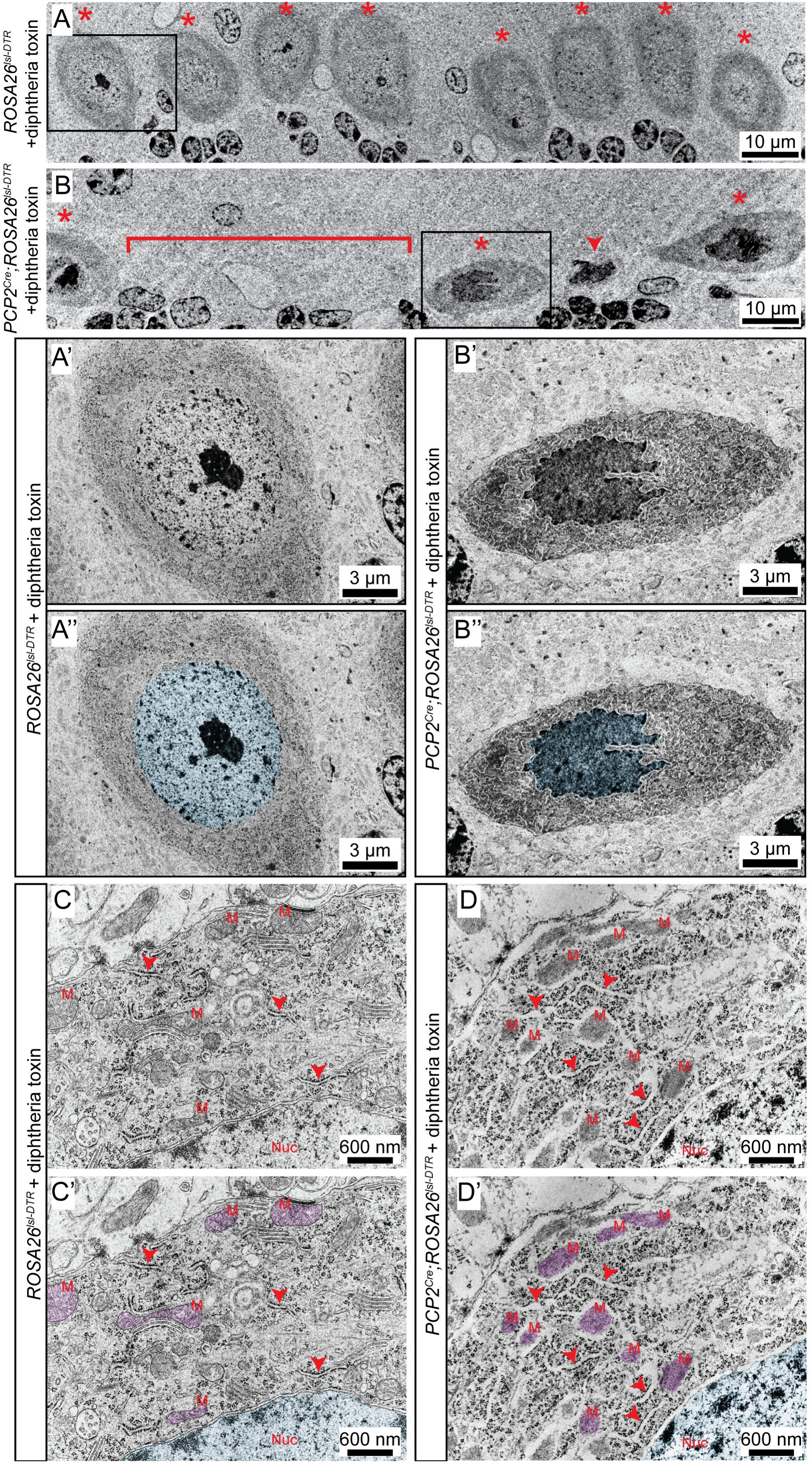
Transmission electron microscopy confirms Purkinje cell loss and reveals ultrastructural signs of neurodegeneration in remaining cells. A-B) Purkinje cell somata from a control mouse injected with diphtheria toxin (A) and an *PCP2^Cre^;ROSA26^lsl-DTR^* mouse injected with diphtheria toxin (B). Each asterisk indicates a Purkinje cell soma. Arrowhead indicates shrunken Purkinje cell soma. Bracket indicates a gap in the Purkinje cell layer. Black boxes indicate locations of insets (A’) and (B’). Scale bar = 10 μm. A’ and B’) Insets of Purkinje cell somata from a control mouse (A’) and an *PCP2^Cre^;ROSA26^lsl-DTR^* mouse (B’). Scale bar = 6 μm. A’’ and B’’) Colorized versions of (A’) and (B’) with the nucleus indicated in blue. C-D) Ultrastructural features in a Purkinje cell soma from a control mouse injected with diphtheria toxin (C) and an *PCP2^Cre^;ROSA26^lsl-DTR^* mouse injected with diphtheria toxin (D). Scale bar = 600 nm. Arrowheads indicate ER. M = mitochondrion; Nuc = nucleus. C’ and D’) Colorized versions of (C) and (D) with the nucleus indicated in blue and mitochondria indicated in magenta. *ROSA26^lsl-DTR^*: N = 1, n = 4; *PCP2^Cre^;ROSA26^lsl-DTR^*: N = 1, n = 4.

### Adult-onset Purkinje cell loss initiates a complex motor phenotype that includes ataxia, tremor, and dystonia

We next asked: what is the effect of adult-onset, Purkinje cell-specific loss on motor function? To answer this question, we injected *PCP2^Cre^;ROSA26^lsl-DTR^* mice with diphtheria toxin (25 ng/g, List Labs) three times per day for three consecutive days and then recorded their motor behavior (Fig. 3A). Mice received diphtheria toxin injections on days 1 through 3 (Fig. 3A). Twenty-nine out of 44 mice (65.9%) displayed no motor impairments before day 6 of the experiment (Fig. 3B). In 41 out of 44 mice (93.2%), the first type of abnormal behavior to appear was ataxia (Fig. 3B-C), characterized by abnormal, unsteady gait, dysmetria, and dragging the tail base seemingly for stabilization (Video 1). Upon onset, ataxia usually persisted throughout the days the mice were observed, often in combination with other impairments (41 out of 44 mice, or 93.2%; Fig. 3B-C). One such additional impairment was an action tremor evident in the forepaws, head, or whole body (27 out of 44 mice, or 61.4%; Videos 2 and 3). Interestingly, over the course of several days, mice that developed tremor eventually lost the tremor, reverting to a purely ataxic phenotype (Fig. 3B-C). The third motor impairment that some mice developed was dystonia (10 out of 44; 22.7%), appearing as stiff hyperextensions of the hindlimbs that could intensify into twisting of the rear half of the body (Fig. 3G; Video 4). Mice displayed dystonia in combination with ataxia or both ataxia and tremor (Fig. 2B-C). These mice, if not sacrificed for histological examination upon the day of onset, eventually lost the dystonia, reverting to a purely ataxic phenotype (Fig. 3B-C). By day 19, three of the remaining six mice displayed predominantly ataxia, and the other three mice had surprisingly reverted to normal motor behavior (Fig. 3B-C). We observed that *PCP2^Cre^;ROSA26^lsl-DTR^* mice reached a stable motor phenotype by day 16; therefore, we continued observations for three additional days to be certain of stabilization and subsequently sacrificed the mice on day 19 of the experiment. Altogether, these results show that adult-onset, Purkinje cell-specific loss can drive ataxia, tremor, and dystonia, and that this behavioral phenotype is often dynamic, progressive, and complex.

**Figure 3:**
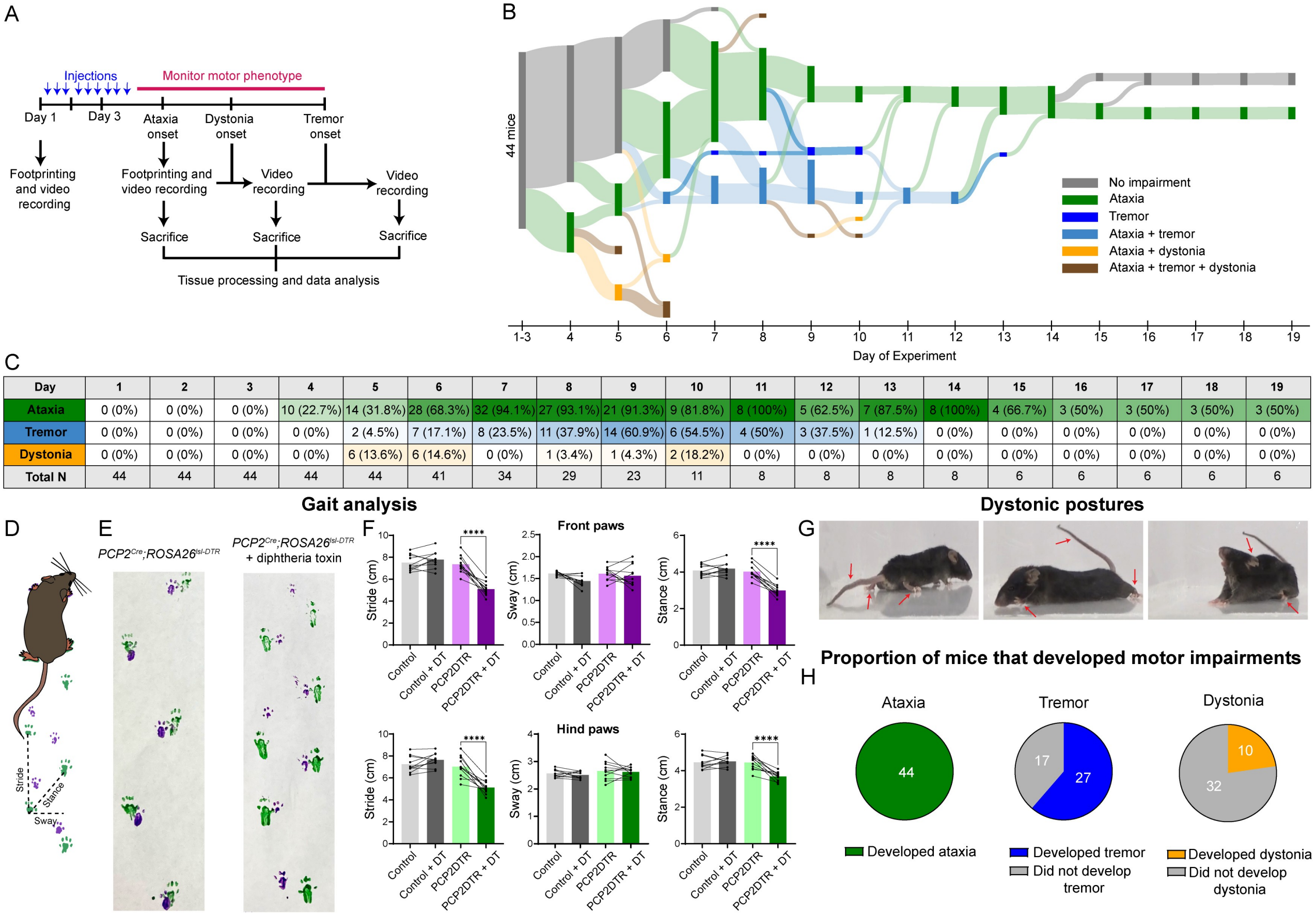
Adult-onset Purkinje cell loss causes a dynamic, cumulative motor phenotype that can include ataxia, tremor, and dystonia within an individual mouse. Each mouse received diphtheria toxin injections on days 1-3. A) Diagram of experimental pipeline. B) Sankey plot showing the change in motor phenotype over time. The heights of the bars are proportional to the number of mice observed with each phenotype on each day. C) Table showing the change in motor phenotype over time. The bottom row lists the total number of mice observed on each day. Each cell contains the number and percentage of mice with each phenotype on that day, and cells are colored based on percentage. N = 44. D) Schematic of a mouse performing the footprinting assay. Front paws were painted purple, and hind paws were painted green. E) Representative footprinting results from an *PCP2^Cre^;ROSA26^lsl-DTR^* mouse before and after diphtheria toxin injections. F) Quantification of gait parameters of control and degeneration mice before and after diphtheria toxin injections. **** = p < 0.0001. Control: N = 9; Degeneration: N = 10. G) Video stills of an *PCP2^Cre^;ROSA26^lsl-DTR^* mouse displaying dystonia after diphtheria toxin injections. Arrows indicate dystonic postures. H) Proportion of mice that developed each motor impairment at any point during the experiment. PCP2DTR = *PCP2^Cre^;ROSA26^lsl-DTR^*, DT = diphtheria toxin.

The complex motor phenotypes of mice with adult-onset Purkinje cell loss were assessed every day after the first injection by a trained observer (Fig. 3A). Once a motor impairment was identified, we sought to quantify the extent of the motor abnormalities that contributed to the phenotype. We quantified the changes in gait that occurred when mice displayed predominantly ataxia by measuring changes in foot placement while mice walked in a straight line before and after diphtheria toxin injections to (Fig. 3D-F). We found that *PCP2^Cre^;ROSA26^lsl-DTR^* mice had shorter steps after diphtheria toxin injections compared to before injections, reflected by significantly reduced stride and stance, similar to gait parameters observed in other mouse models of ataxia^72–74^. In contrast, the gait measurements of control mice did not differ before and after injections (Fig. 3E and F). Mice experiencing dystonia are known to display hyperextended hind limbs, stiff tails, splayed toes, and overall abnormal postures^75,76^; therefore, mice displaying any of these well-defined movements were classified as “dystonic” (Fig. 3G). Ten of the 44 mice examined (22.7%) were classified as dystonic at some point over the course of the experiment (Fig. 3H). Mice that displayed visible rhythmic shaking of any part of the body during a two-minute video recording were classified as having tremor. Of the 44 mice examined, 27 mice (61.4%) developed tremor after diphtheria toxin administration (Fig. 3H).

### Purkinje cell degeneration causes abnormal firing in cerebellar nuclei neurons

To investigate how Purkinje cell loss causes the observed motor impairments, we next asked whether progressive Purkinje cell degeneration influences the functional output of the cerebellum. The cerebellar nuclei receive direct input from nearly all Purkinje cells and represent the primary output from the cerebellum to other parts of the motor circuit^77^. Previously, we identified distinct firing signatures of interposed nucleus neurons in mouse models of ataxia, tremor, and dystonia and found that using optogenetics to induce these signatures results in each motor phenotype in otherwise healthy mice. Importantly, not all cells recorded from each phenotype carried the abnormal signature, though higher proportions of abnormal cells were associated with more severe phenotypes^78^. Therefore, we hypothesized that the firing properties of a proportion of neurons in the interposed nuclei would change over time to reflect the behavioral changes caused by Purkinje cell degeneration in *PCP2^Cre^;ROSA26^lsl-DTR^* mice injected with diphtheria toxin.

To test this hypothesis, we injected control mice and *PCP2^Cre^;ROSA26^lsl-DTR^* mice with diphtheria toxin (25 ng/g, List Labs) and performed single-unit awake recordings for three consecutive days afterward (Fig. 4A). Qualitatively, on the days that the mice displayed each motor impairment, a subset of the interposed nuclei contained neurons displayed firing patterns that appeared drastically different from control cells (Fig. 4B). We therefore quantified the proportion of neurons from each phenotype that displayed control-like or abnormal firing to determine if there was a higher proportion of abnormal cells in mice with increasing motor phenotype severity. To do this, we calculated four spike train features from each recording, similar to our previous work, to evaluate spike rate, irregularity, and pauses^78^. These four features were firing rate (number of spikes per second of recording), coefficient of variation (CV) as a measure of global firing rate irregularity, CV2 as a measure of spike-to-spike firing rate irregularity^79^, as well as the percentage of interspike intervals (ISIs) longer than 100 ms (ISI_>100_). We then classified cells as “control-like” if all four spike train features fell within the ranges of the same features in control neurons. Cells with three or fewer features within the ranges of control cells were classified as “abnormal”. We found that, similar to non-degenerative motor disorders^78^, increasing phenotype severity was associated with higher percentages of nuclei neurons with abnormal firing properties, with only ataxia + dystonia as an exception (control, 0.0%; ataxia, 27.8%; ataxia + dystonia 13.3%; ataxia + tremor 35.7%; ataxia + tremor + dystonia, 43.9%; Fig. 4C).

**Figure 4:**
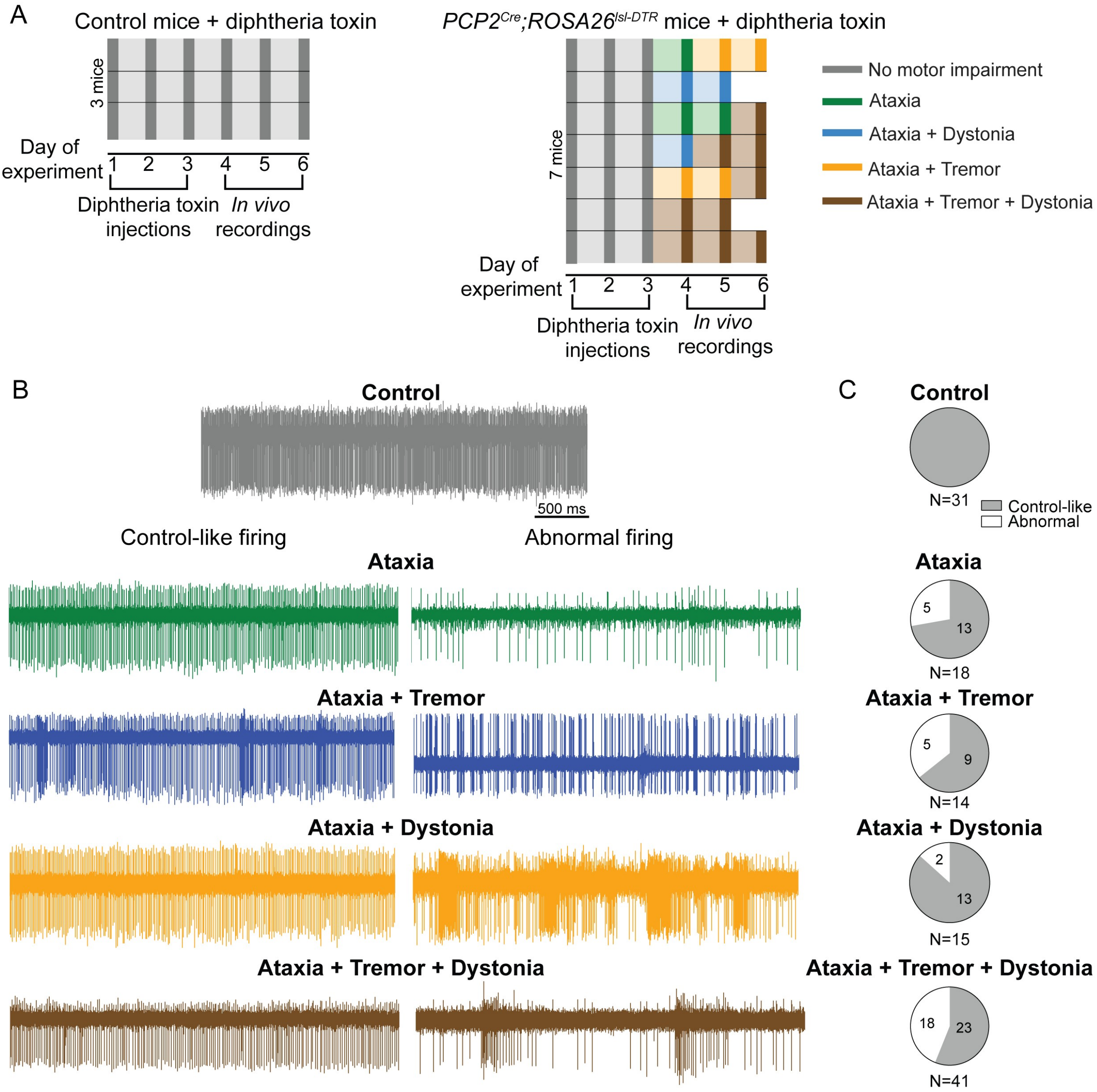
Ongoing adult-onset Purkinje cell loss alters cerebellar nuclei cell firing patterns. A) Experimental design and progression of the motor phenotype in individual mice. B) Example traces recorded from the interposed nuclei of mice with different motor impairments. C) Proportion of cerebellar nuclei cells with typical and abnormal firing patterns found in each motor impairment. Control: N = 3, n = 31; ataxia: N = 2, n = 18; ataxia + tremor: N = 2, n = 14; ataxia + dystonia: N = 2, n = 15; ataxia + tremor + dystonia: N = 5, n = 41. Total Ns: Control: N = 3, n = 31; Experimental: N = 11, n = 88.

We next sought to determine whether there was a consistent firing feature that was abnormal in each phenotype. Interestingly, the vast majority of abnormal cells differed from control cells with at least one of the irregularity or pause measurements. Further, abnormal cells tended to have higher values for CV, CV2, and/or ISI_>100_ compared to the control range (Fig. 5A-B). Of the 88 cells recorded from mice with abnormal movements, which included 30 abnormal cells (34.1% of total), only one (1.1% of total, 3.3% of abnormal) had a lower CV and/or CV2 while 26 (29.5% of total, 86.7% of abnormal) had a higher CV, CV2, and/or ISI_>100_. It is important to note that it is impossible to have a lower ISI_>100_ compared to control cells because some control cells did not have any ISIs that were longer than 100 ms. Therefore, abnormal cells cannot have a lower ISI_>100_ than the range of controls because the range minimum of control mice was 0%.

**Figure 5:**
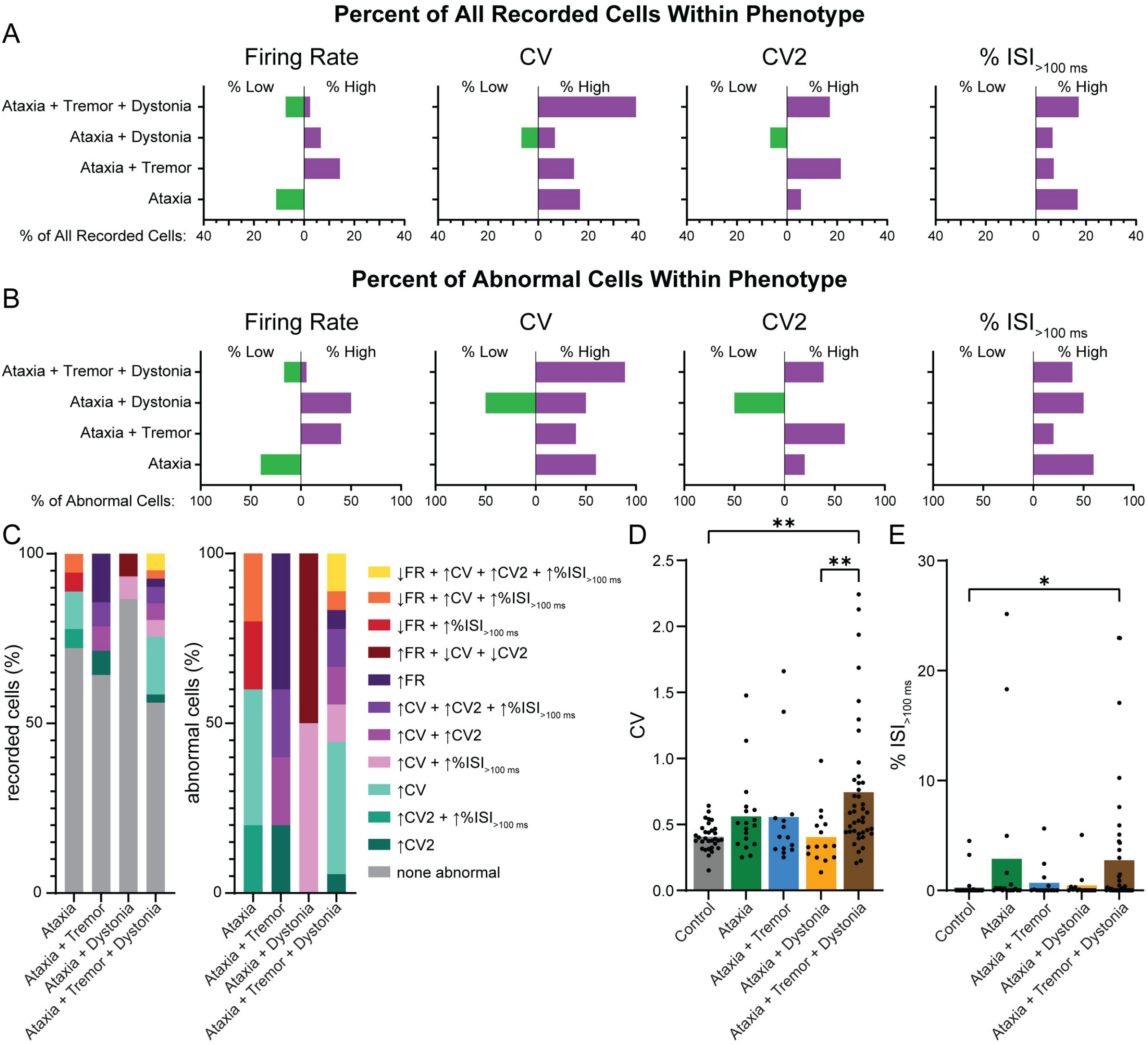
Irregularity of cerebellar nuclei neuron firing patterns is a core feature of motor impairment resulting from ongoing adult-onset Purkinje cell degeneration in mice. A) Representation of the percentage of all recorded cells within each phenotype that are above or below the range of control cells from each motor impairment. B) Representation of the percentage of abnormal cells within each phenotype that are above or below the range of control cells from each motor impairment. C) Representation of the variety of abnormal cell firing profiles of all recorded cells during each motor impairment. The percentage of cells relative to all recorded cells within each phenotype is shown on the left, while the percentage of cells relative to all abnormal cells within each phenotype is shown on the right. D-E) CV (D) and ISI_>100_ (E) of cells recorded from control mice and *PCP2^Cre^;ROSA26^lsl-DTR^* mice, grouped by motor impairment. Control: N = 3, n = 31; ataxia: N = 2, n = 18; ataxia + tremor: N = 2, n = 14; ataxia + dystonia: N = 2, n = 15; ataxia + tremor + dystonia: N = 5, n = 41. Total Ns: Control: N = 3, n = 31; Experimental: N = 11, n = 88. FR = firing rate (spikes/s), CV = coefficient of variance, ISI_>100_ = percentage of interspike intervals greater than 100 ms. ** = p < 0.01, * = p < 0.05.

We observed that about half of abnormal cells had multiple abnormalities in their firing features (53.3%; Fig. 5C). While most abnormal cells exhibited aberrant CV, CV2, and/or ISI_>100_, the increased proportion of pauses and altered irregularity were not always linked. 50% of abnormal cells exhibited abnormal CV and/or CV2 while maintaining a normal proportion of pauses. Meanwhile, only one cell that had elevated ISI_>100_ did not also have abnormal CV and/or CV2, suggesting that, while increased pausing is commonly associated with increased firing pattern irregularity, pauses were not always driving irregularity in the context of Purkinje cell degeneration. While all motor phenotypes contained cells with multiple spike abnormalities, only ataxia + tremor + dystonia mice had cells that differed from controls with all four features simultaneously (Fig. 5C). In addition to having the largest proportion of abnormal cells, ataxia + tremor + dystonia mice also had the widest variety of abnormal cells (Fig. 5C). Together, these data suggest that irregularity and pauses of cerebellar nuclei neuron firing patterns may be a core feature of cerebellar impairment resulting from Purkinje cell degeneration while the proportion of abnormal cells and variability in firing features across the population may influence the severity or presentation of resulting motor phenotypes.

Finally, we determined whether the population of cells from each phenotype were significantly different from control animals over these specific features. The population of cerebellar nuclei neurons from mice with ataxia + tremor + dystonia had significantly higher CV and ISI_>100_ relative to control mice, while we did not find a significant difference between the populations of cells from other phenotypes (Fig. 5C-D and Fig. S2). Altogether, these electrophysiology data suggest that Purkinje cell degeneration causes a consistent shift towards more irregular firing patterns and a higher proportion of long pauses in interposed nucleus neurons of mice with ataxia + tremor + dystonia. These results also suggest that subtle and sporadic changes in spike train features in the interposed nucleus occur with each of the earlier motor impairments. Collectively however, perhaps the most surprising outcome of these experiments was that even when a large proportion of neurons had control-like firing activity, their output was not able to prevent abnormal behavior.

### The presentation of the Purkinje cell degeneration-induced motor phenotype is dose-dependent

Previous work suggests that lower amounts of Purkinje cell loss are associated with ataxia or tremor alone, whereas higher amounts of Purkinje cell loss are associated with both ataxia and tremor^59,60^. Therefore, we sought to determine whether the extent of Purkinje cell loss in our model impacts the presentation of motor impairments. We exposed mice to different doses of diphtheria toxin (Sigma; low dose: 5 ng/g; intermediate dose: 10 ng/g; high dose: 15 ng/g) to titrate the amount of Purkinje cell degeneration. While control mice that lacked the diphtheria toxin receptor were unaffected by any dose (Fig. 6A), we found that the severity of the motor phenotype was proportional to the dose for mice that expressed the diphtheria toxin receptor, where the higher the dose resulted in more complex and longer-lasting motor impairments (Fig. 6B-D). For example, of the three mice injected with the low dose, one mouse displayed ataxia, and the other two had no motor impairments (Fig. 6B). In contrast, all of the mice injected with the intermediate or high dose developed some combination of ataxia, tremor, and/or dystonia (Fig. 6C-D).

**Figure 6:**
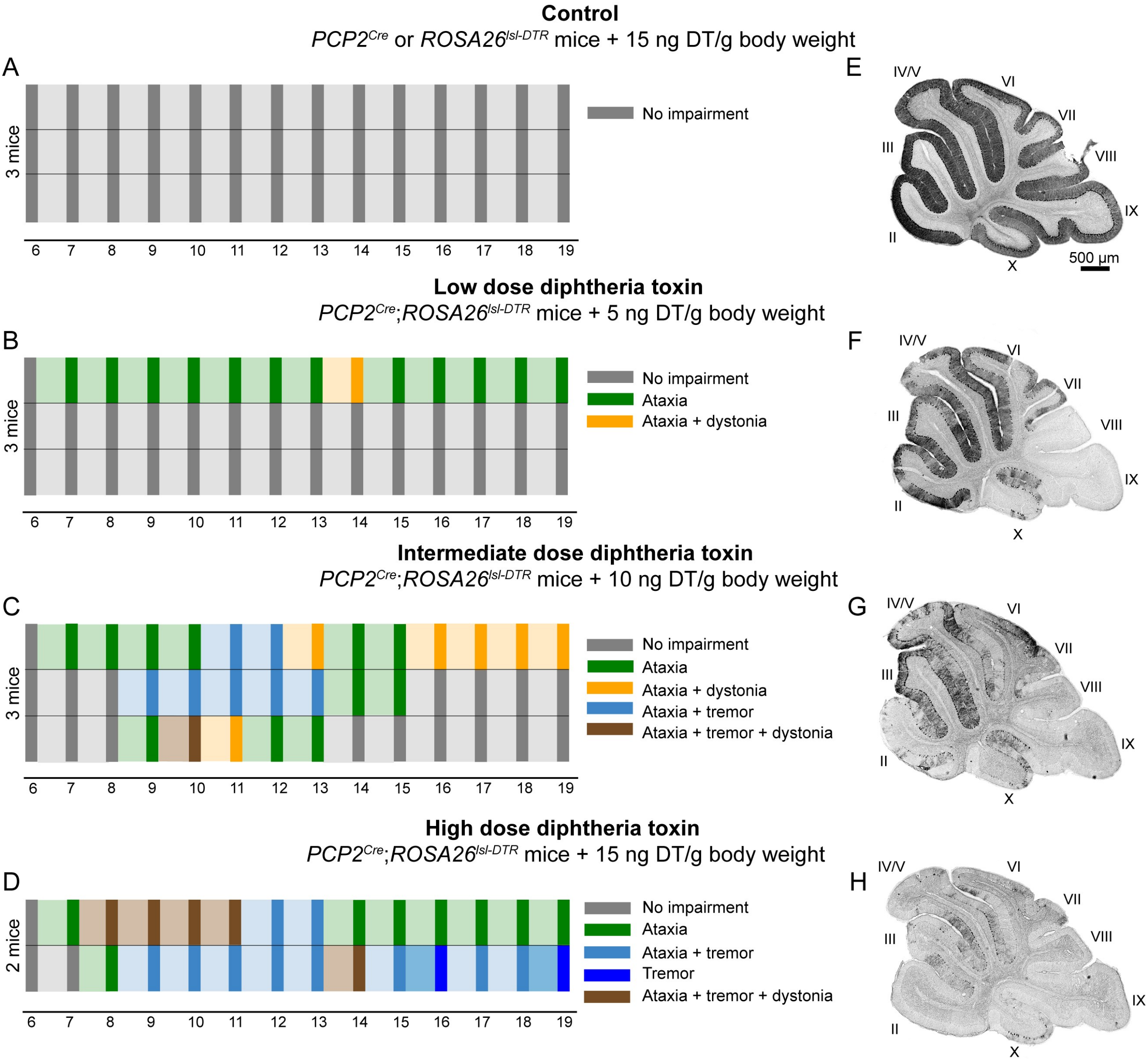
The presentation of the motor phenotype and the severity of Purkinje cell loss depend upon the diphtheria toxin dosage. Each mouse received injections of Sigma diphtheria toxin on days 1-5. A) Motor phenotype progression of control mice injected with 15 ng diphtheria toxin/g body weight. Each row represents one mouse. B-D) Motor phenotype progression of *PCP2^Cre^;ROSA26^lsl-DTR^* mice injected with 5 ng/g (low dose; B), 10 ng/g (intermediate dose; C), or 15 ng/g (high dose; D). E) Sagittal cerebellar tissue section from a control mouse, immunostained for calbindin. Scale bar = 500 μm. F-H) Sagittal cerebellar tissue section from an *PCP2^Cre^;ROSA26^lsl-DTR^* mouse injected with a low dose (F), intermediate dose (G), and high dose (H), immunostained for calbindin. Cerebellar lobules are labeled with Roman numerals. Control: N = 3; low dose: N = 3; intermediate dose: N = 3; high dose: N = 2. Total Ns: Control: N = 3, Experimental: N = 8.

The extent of Purkinje cell loss was detected by histology and immunohistochemistry when mice were sacrificed on day 19. We found that the extent of Purkinje cell loss was correlated with the dose of diphtheria toxin. Importantly, the motor phenotype also appeared to increase in complexity with the extent of Purkinje cell loss. Control mice had no Purkinje cell loss and no motor impairments (Fig. 6A and 6E). Within the low dose group, the extent of Purkinje cell loss varied. The two mice with no motor impairments had minimal Purkinje cell loss, whereas the mouse that displayed ataxia had a profound loss of Purkinje cells in lobules VIII, IX, and ventral lobule X (Fig. 6B and 6F). Similar to the low dose, in *PCP2^Cre^;ROSA26^lsl-DTR^* mice injected with the intermediate dose, lobules VIII, IX, and lobule X were nearly devoid of Purkinje cells except for the presence of cells in the sulcus of lobules IX-X. The intermediate dose caused additional Purkinje loss in the anterior region, particularly lobule II (Fig. 6C and 6G). *PCP2^Cre^;ROSA26^lsl-DTR^* mice injected with the high dose had the most profound Purkinje cell loss, with most of the surviving Purkinje cells located deep in the folds of lobules III and IV/V (Fig. 6D and 6H). Altogether, we found that the extent of Purkinje cell loss and the manifestation of cerebellar motor phenotypes were both dose-dependent.

### Different Purkinje cell loss-induced motor impairments are accompanied by neurodegeneration in distinct cerebellar regions

Despite the confirmed expression of DTR in all lobules of *PCP2^Cre^;ROSA26^lsl-DTR^* mice^66^ (Fig. 1E and Supplementary Fig. 1B), we observed that the severity of Purkinje cell loss depended on the region of the cerebellum, rather than affecting all lobules equally (Fig. 6F-H). Therefore, we hypothesized that the localization and severity of Purkinje cell loss determine the onset of different motor impairments over time. To test this hypothesis, we injected mice with the same dose of diphtheria toxin (25 ng/g, List Labs) and examined cellular vulnerability at the onset of different motor impairments: ataxia, ataxia + tremor, and ataxia + tremor + dystonia. Given the reliability of inducing one or more motor impairments, each mouse was sorted into one of the three motor impairment groups prior to diphtheria toxin injections and monitored until it displayed that impairment, at which time it was sacrificed (Fig. 3A). Mice that did not display the expected impairment by day 12 were sacrificed, and the brains were not used for this particular experiment. Control mice injected with diphtheria toxin were sacrificed at the same time point as mice with ataxia + tremor + dystonia, the latest to develop.

Calbindin expression can be downregulated prior to Purkinje cell loss in mouse models with neurodegenerative ataxia^80–82^, and dynamic calbindin expression and staining artifacts can affect the visualization of Purkinje cells, creating the false appearance of Purkinje cell loss or obscuring true patterns of loss^83^. To ensure an accurate count of surviving Purkinje cells, we used Neutral Red, a dye that ubiquitously stains lysosomes, to label all surviving cells in cerebellar tissue^83,84^. We additionally performed immunohistochemistry with a calbindin antibody to improve visualization of Purkinje cells. Purkinje cell somata were counted in midline sections and in sections at the level of the dentate nucleus to examine Purkinje cell density in the cerebellar vermis and hemisphere, anatomically distinct subdivisions of the cerebellum with known differential susceptibility to degeneration and toxins^85–88^ (Fig. 7A and 7B). We first counted the total number of Purkinje cells remaining in the vermis and hemisphere for each phenotype. We found that the total Purkinje cell linear density (the number of Purkinje cells divided by the length of the Purkinje cell layer present in the entire cerebellar section analyzed) of mice with predominant ataxia was not significantly different compared to controls in either the vermis or hemisphere (Fig. 7C and 7D). The total Purkinje cell linear density of mice with ataxia + tremor was significantly reduced compared to controls in the midline vermis but not the hemisphere (Fig. 7C and 7D). Mice with ataxia + tremor + dystonia had significantly reduced total Purkinje cell linear density compared to all three other groups in both the midline vermis and the hemisphere (Fig. 7C and 7D).

**Figure 7:**
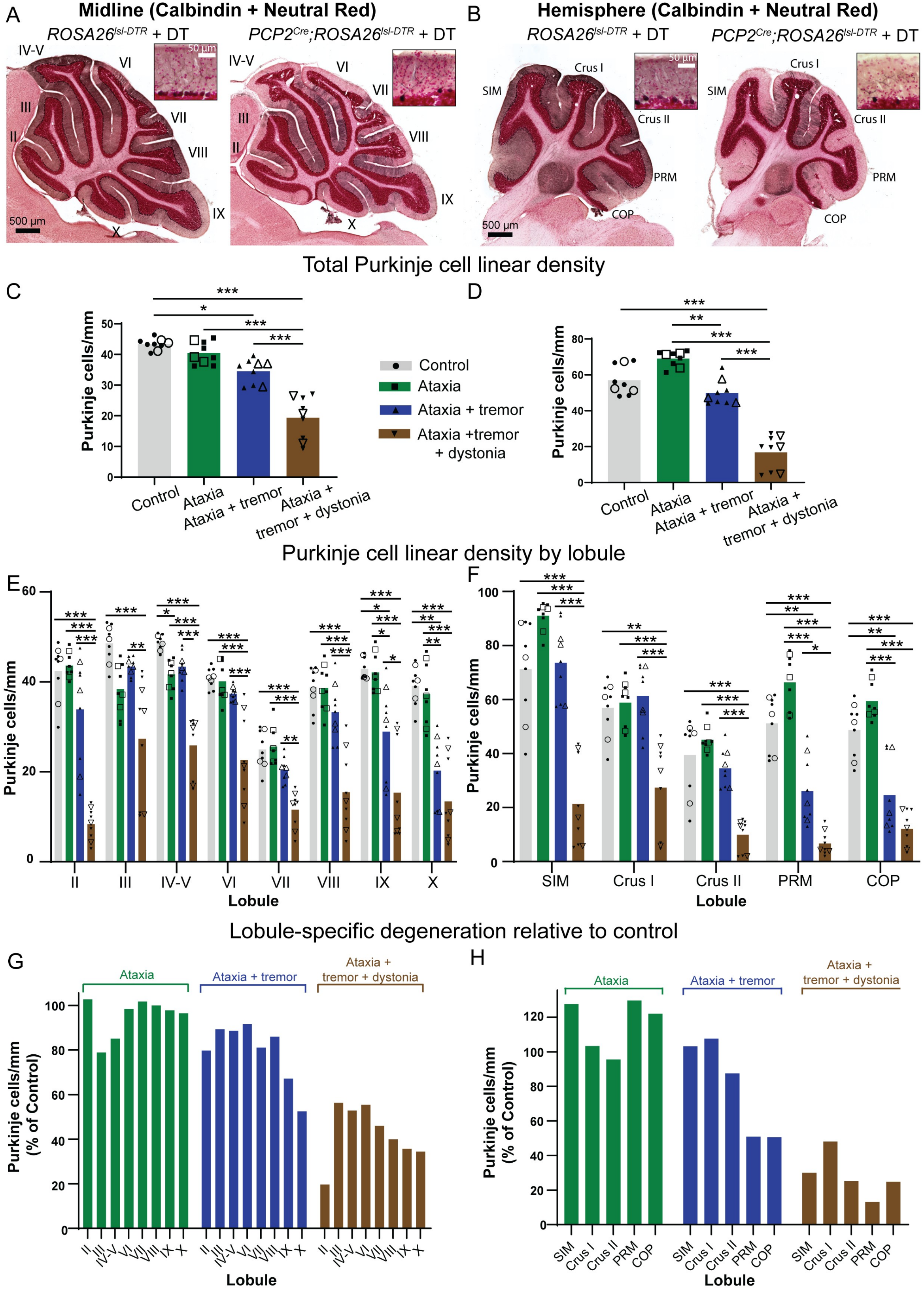
Mice with different presentations of motor dysfunction have different localization of Purkinje cell loss. A-B) Cerebellar tissue sections taken from the midline vermis (A) and hemisphere (B) after diphtheria toxin injections and stained with calbindin antibody and Neutral Red. Scale bar = 500 μm. Inset scale bar = 50 μm. C-D) Total Purkinje cell density in the midline vermis (C) and hemisphere (D) of control mice, mice with ataxia, mice with ataxia + tremor, and mice with ataxia + tremor + dystonia. Purkinje cells were counted in two midline and two hemisphere sections per mouse with three mice per group. F) Purkinje cell density in each lobule in the midline vermis (E) and hemisphere (F) for each group. G-H) Purkinje cell density in each lobule relative to controls for each *PCP2^Cre^;ROSA26^lsl-DTR^* behavioral group. Values from three mice per group were averaged and divided by the average values from the control group. Each group: N = 3 mice, n = 2 midline sections and 2 hemisphere sections. Total Ns: Control: N = 3, n = 4; Experimental: N = 9, n = 12. *** = p < 0.001, ** = p < 0.01, * = p < 0.05. Cerebellar lobules are labeled with Roman numerals. Open shapes represent mouse averages, and closed shapes represent individual data points.

Cerebellar function and susceptibility to degeneration also vary across lobules^89–92^. Therefore, we sought to determine whether cerebellar degeneration differed across lobules in each of the motor phenotypes. To do this, Purkinje cells from each of the midline and the hemisphere sections were classified by lobule. Here, we found differing patterns of degeneration by lobule for each phenotype. In mice with predominant ataxia, Purkinje cell linear density was significantly reduced compared to controls in lobules IV-V (Fig. 7E and 7F). In contrast, in mice with ataxia + tremor, Purkinje cell linear density was significantly reduced in lobules IX and X, the paramedian lobule, and the copula pyramidis (Fig. 7E and 7F), which are the most posterior regions of the cerebellum. Mice with ataxia + tremor + dystonia had degeneration across all lobules, with significantly reduced Purkinje cell linear density in lobules II-X and the hemispheric lobules (Fig. 7E and 7F).

Next, we sought to create an intuitive reference for the magnitude of Purkinje cell loss within each lobule relative to control associated with each motor phenotype. To do this, in each lobule and behavioral group we normalized the average Purkinje cell linear densities to the average control Purkinje cell linear density for that lobule. Overall, Purkinje cell linear density relative to control decreased as the motor phenotype became more complex (Fig. 7G and 7H). Mice with ataxia resembled control mice in most regions, except lobules III and IV-V, which had 79% and 85% of the Purkinje cell linear density of control mice, respectively (Fig. 7D and 7H). Mice with ataxia + tremor had reduced Purkinje cell linear density in all midline lobules, Crus II, the paramedian lobule, and the copula pyramidis, with the greatest reduction occurring in lobule X (52% of control), the paramedian lobule (51% of control), and the copula pyramidis (51% of control; Fig. 7G and 7H). In mice with ataxia + tremor + dystonia, all midline lobules and the hemispheric lobules had lost at least 40% of the Purkinje cell linear density of control mice (Fig. 7G and 7H). The reduction was most severe in lobule II (20% of control) and the paramedian lobule (13% of control; Fig. 7G and 7H). Overall, these findings suggest that the onset of different motor phenotypes induced by adult-onset Purkinje cell loss results from unique regional patterning of Purkinje cell degeneration across the cerebellum.

## DISCUSSION

The role of Purkinje cell loss in movement disorders, while strongly implicated in ataxia, remains under intense scrutiny in tremor and unclear in dystonia. The significance of Purkinje cell loss for tremor generation has long been the subject of debate, though increasing evidence points to essential tremor being a disorder of cerebellar degeneration^24,93,94^. Historically, dystonia has been considered as a disorder of the basal ganglia. The cerebellum, as part of a dysfunctional motor network, has only recently begun to be recognized as a key contributor to dystonia. Furthermore, ataxia, tremor, and dystonia can share overlapping pathological features, which makes classifying combinations of symptoms into discrete disorders challenging^11,15,95–106^. The comorbidity and overlapping features of these movement disorders have led some to posit that these disorders may have a common pathogenesis, exist along a spectrum of neurodegeneration, or represent variable outcomes of a single disorder^13,98,100,104,105,107–114^. However, multiple questions remained. Could Purkinje cell degeneration alone cause all three types of motor impairments? Further, could Purkinje cell loss result in overlapping ataxia, tremor, and dystonia symptoms within an individual mouse? Using the *PCP2^Cre^;ROSA26^lsl-DTR^* model to induce adult-onset Purkinje cell-specific loss, we found that Purkinje cell loss causes ataxia, tremor, and dystonia, that this loss results in abnormal firing activity of downstream neurons in the cerebellar nuclei, and that the accumulation of each motor impairment is linked to distinct regional degeneration of the cerebellum. Our study provides insight into the involvement of Purkinje cell loss in ataxia, tremor, and dystonia and the potential mechanisms underlying complex, multi-symptomatic disorders.

### Advantages and limitations of the *PCP2^Cre^;ROSA26^lsl-DTR^* model of Purkinje cell loss

The dynamic, combinatorial, and heterogeneous motor phenotype observed in *PCP2^Cre^;ROSA26^lsl-DTR^* mice injected with diphtheria toxin resembles complex human movement disorders, compressed into days rather than years or decades. In humans, ataxia, tremor, and dystonia often present in combination^11,15,95–103^, and as time passes, motor symptoms can worsen and spread, improve, or spontaneously disappear, with ataxia, tremor, and dystonia appearing at different stages of disease and clinical features being highly variable among individuals^10,115–117^. This phenomenon is modeled in *PCP2^Cre^;ROSA26^lsl-DTR^* mice, in which distinct motor impairments phase in and out over time with inter-individual variability, despite all mice in an experiment receiving the same dose of diphtheria toxin. This variability is another strength of the model, in that it enables the study of heterogeneous functional outputs from a singular principal insult. The transitions between types of motor impairments can be used to model the progression of human disease, enabling the study of the neuropathology and pathophysiology underlying the emergence, progression, and recovery of movement disorders.

Human postmortem tissue has been studied to understand the neuropathology of movement disorders such as ataxia, tremor, and dystonia^24–29,118^, but these studies are limited by their emphasis on end-state disease, which cannot be used to link neuropathological changes in a progressive disorder to the onset of symptoms. Classic rodent models of Purkinje cell loss, many of which display tremor or dystonia in addition to ataxia^119–127^, have enabled more in-depth study of movement disorder pathology. However, these models originate from engineered or spontaneous genetic mutations that are expressed in multiple cell types, and neurodegeneration often begins before adulthood, while the cerebellum is still developing, leaving the direct effects of Purkinje cell loss on motor behavior difficult to extrapolate. Here lies a major advantage of the *PCP2^Cre^;ROSA26^lsl-DTR^* model: it expresses DTR specifically in Purkinje cells, and the initiation of Purkinje cell loss is controlled by when diphtheria toxin is injected. This model enables maximum control over the cell type-specificity and timing of the initiation of Purkinje cell loss, allowing one to model the consequences of Purkinje cell loss in isolation, without confounding variables such as the neuroplasticity that occurs during cerebellar development, the simultaneous degeneration of other cell types, or mutations in genes expressed in other tissues.

Despite the many advantages, there are limitations to this model. Importantly, our model does not preclude the possibility of additional cell types dying as a result of diphtheria toxin-induced Purkinje cell degeneration. In fact, downstream cell death may contribute to the observed motor impairments. However, the specificity of our model ensures that this would be a secondary effect of targeted Purkinje cell degeneration rather than an independent disease process. Another limitation of the *PCP2^Cre^;ROSA26^lsl-DTR^* model is that it is not a model of a specific human disease. The rapid neurodegeneration in the *PCP2^Cre^;ROSA26^lsl-DTR^* model, with near-total Purkinje cell loss occurring within three weeks, also does not reflect the rate of degeneration in human disease. Because Purkinje cell loss in humans occurs by other mechanisms, we cannot be certain that the neurodegenerative process in *PCP2^Cre^;ROSA26^lsl-DTR^* mice precisely replicates human neurodegeneration. Despite these limitations, our model reproduces the types of motor impairments seen in human movement disorders and enables the study of the direct consequences of Purkinje cell loss in the absence of other neurodevelopmental or disease processes.

Previous studies have used toxins to selectively kill Purkinje cells in rodents and found that toxin-induced Purkinje cell loss results in ataxia, tremor, and abnormal muscle tone of the limbs^66,128–131^, supporting our findings that selective loss of Purkinje cells can cause these motor impairments. In addition, a recent study that used the *PCP2^Cre^;ROSA26^lsl-DTR^* mouse to study seizure susceptibility found that the mice partially recover motor function several weeks after diphtheria toxin injection, with improved motor coordination as assessed by beam walking and accelerating rotarod tests^66^, further supporting the findings of our study. However, previous studies have not investigated the specific, time-dependent anatomical and physiological substrates of distinct motor impairments induced by Purkinje cell loss. In this study, we characterized the temporally dynamic motor phenotype and used it to link specific motor impairments to anatomical and physiological changes in the cerebellum. In this way, we investigated the mechanisms by which Purkinje cell-specific degeneration contributes to distinct motor impairments.

### Progressive anatomical changes during adult-onset Purkinje cell loss

Ataxia is typically the first motor impairment to appear in *PCP2^Cre^;ROSA26^lsl-DTR^* mice injected with diphtheria toxin. Later in the experiment, tremor and/or dystonia appear in some *PCP2^Cre^;ROSA26^lsl-DTR^* mice and then fade, leaving the mice with predominant ataxia. A similar phenomenon has been observed in a study of acute cerebellar lesions due to gunshot wounds, in which ataxia tended to occur in the early and later stages of extensive lesions^132^. In our study, in *PCP2^Cre^;ROSA26^lsl-DTR^* mice with early-stage ataxia, significantly reduced Purkinje cell linear density occurred in lobule IV-V, though the total Purkinje cell linear density was not significantly reduced compared to control mice. This leads us to surmise that Purkinje cell dysfunction, rather than significant loss, may contribute to early-stage ataxia. In contrast, in mice sacrificed late in the experiment, the majority of Purkinje cells have degenerated. Therefore, we suggest that neurodegenerative ataxia can be due to either the loss of function or the gain of abnormal function depending on the stage of progression. From an electrophysiological perspective, ataxia has traditionally been considered as a loss-of-function disorder, in which the absence of Purkinje cell signaling causes motor incoordination^74^. However, Purkinje cell dysfunction can cause ataxia prior to cell death in certain models^133–136^. We hypothesize that early-stage ataxia in our *PCP2^Cre^;ROSA26^lsl-DTR^* mice is due largely to Purkinje cell dysfunction, although loss of Purkinje cells in the anterior lobules is a contributing factor, whereas late-stage ataxia is due to the near total loss of Purkinje cells.

We found that when mice presented with different motor impairments, distinct regions of the cerebellum experienced different extents of Purkinje cell loss. Although the total Purkinje cell linear density in the midline vermis was not significantly reduced in mice with ataxia compared to control mice, Purkinje cell linear density in lobule IV-V of the vermis in mice with ataxia was significantly reduced compared to controls. Similarly, while the total Purkinje cell linear density in the hemisphere was not significantly reduced in mice with ataxia + tremor compared to control mice, Purkinje cell linear density in the paramedian lobule and copula pyramidis of the hemisphere in mice with ataxia + tremor was significantly reduced compared to controls. This suggests that the region in which Purkinje cell loss occurs, in addition to the number of cells lost, may be important for determining the presentation of the motor phenotype. This idea is supported by previous studies, in which cerebellar deficits have been mapped to different regions of the cerebellar topographic map^137^, and distinct patterns of cerebellar degeneration can define different disease subtypes in humans^138,139^ as well as lead to different motor phenotypes in rodents^59,61^. Therefore, the complex, combinatorial motor phenotype of the *PCP2^Cre^;ROSA26^lsl-DTR^* model is likely due to the progressive dysfunction, degeneration, and the loss of Purkinje cells in different regions of the cerebellum. In future studies, it would be interesting to understand how the loss of Purkinje cells relates to the structural and functional topography of the cerebellum and how each region might contribute to the dysfunction of specific body parts that are affected in ataxia, dystonia, and tremor.

### Downstream physiological changes during adult-onset Purkinje cell loss

We found that, in mice that display ataxia + tremor + dystonia due to Purkinje cell degeneration, neurons in the interposed nucleus fire more irregularly and with a higher proportion of long pauses compared to controls. This firing pattern is similar to those identified in two other mouse models of neurodegenerative ataxia, in which neurons in the interposed nucleus fire more irregularly and have more pauses than in control mice^78^. In *PCP2^Cre^;ROSA26^lsl-DTR^* mice with predominant ataxia, ataxia + tremor, or ataxia + dystonia, the firing activity of the population was not significantly different based on the four spike train features analyzed. However, some cells in all motor impairment populations were found to fire abnormally. This is reminiscent of previous work that found that the proportion of abnormally firing neurons in the cerebellar nuclei increases with increasing severity of motor phenotype^78^. Nearly all neurons with firing features outside of the range of control cells displayed increased irregularity, suggesting abnormal patterning of cerebellar nuclei firing as a common impairment caused by adult Purkinje cell degeneration.

We found that in mice with adult-onset Purkinje cell degeneration, a large proportion of cerebellar nuclei neurons fire in a control-like manner. Similar findings have been observed in other studies of Purkinje cell-specific ablation. A recent study that also performed *in vivo* single-unit recordings in *PCP2^Cre^;ROSA26^lsl-DTR^* mice found that cerebellar nuclei firing activity is comparable to that control mice^66^, although cells were recorded 4-6 weeks after Purkinje cell ablation, whereas in our study, cells were recorded during Purkinje cell degeneration. In another model, in which the majority of Purkinje cells are lost by two weeks of age, the firing rates of cerebellar nuclei cells in juvenile and adult mice remain similar to controls^140^. Control-like firing of Purkinje cell target neurons has also been observed in spontaneous mutants with Purkinje cell loss, such as *Purkinje cell degeneration* (*pcd*) and *lurcher*, in which firing of vestibular nuclei neurons and interposed nuclei neurons, respectively, are similar to controls^141,142^.

Why are there so many cerebellar nuclei neurons with seemingly normal physiology despite the apparent loss of their Purkinje cell inputs? Dynamic cellular processes that occur during progressive Purkinje cell degeneration may allow the cerebellum to compensate for Purkinje cell loss at the level of the cerebellar nuclei. Possible compensatory mechanisms include increased sprouting of Purkinje cell axon terminals and reinnervation of target neurons, which has been implicated in essential tremor and mice with Purkinje cell loss^143,144^; changes in synaptic connectivity between cerebellar nuclei neurons, as suggested in several models with Purkinje cell loss^141^; or the formation of Purkinje cell axonal torpedoes, a hallmark of neurodegeneration that has recently been found to enhance Purkinje cell action potential fidelity and cerebellar function^145^. In addition, cerebellar nuclei neurons can degenerate following the onset of Purkinje cell loss^146–150^, and we may have recorded from a subpopulation of the most adaptable surviving cells, rather than sampling the original population of interposed nuclei neurons. Large-scale, population recordings in the cerebellar nuclei using Neuropixels recordings, for example, could resolve these possibilities. Despite the limitations, our results provide a foundation for understanding the downstream effects of adult-onset Purkinje cell loss on cerebellar output and motor behavior.

### Recovery of motor function despite increasing Purkinje cell loss

By day 14 of the experiment, six out of eight mice that received 25 ng/g doses of List Labs diphtheria toxin displayed a reduction in the severity of their motor impairments, progressing from comorbid motor impairments to predominant ataxia. Of the six mice that were observed until day 19, three mice progressed further, from having ataxia to having no gross motor impairments. A similar phenomenon has been observed in *leaner* mice, in which dystonia and impaired motor performance become less pronounced even as Purkinje cell loss becomes more widespread^119^. Similarly, toxin-injected guinea pigs lose up to 90% of their Purkinje cells and develop ataxia, tremor, and increased hindlimb muscle tone, yet within weeks, the animals display “considerable improvement in coordination”^128^. Remarkable recovery from cerebellar injury has also been observed in humans: soldiers with acute cerebellar injuries due to gunshot wounds recovered most of their motor function within three months of injury, and one recovered within only 12 days^132^. Patients with dystonia can also experience the improvement or disappearance of symptoms over time^115,116^, and motor rehabilitation can facilitate the recovery of motor function in patients with degenerative cerebellar ataxias^151^.

We hypothesize that this improvement of motor function in *PCP2^Cre^;ROSA26^lsl-DTR^* mice may be due to region-specific Purkinje cell degeneration and partial loss progressing to near-total Purkinje cell loss. Previous studies have found that near-total Purkinje cell loss can be preferable to partial Purkinje cell loss or Purkinje cell dysfunction in terms of healthy motor function. For example, ataxia and dystonia in the *tottering* mouse, which has dysfunctional Purkinje cells, can be abolished by crossing the *tottering* mouse with the *pcd* mouse, which has near-total Purkinje cell loss^152^, and tremor in the *weaver* mouse, which has partial Purkinje cell loss, can be abolished by removing the cerebellar vermis^153^. Further evidence that more Purkinje cell loss does not necessarily lead to more severe motor deficits comes from the *pcd* mutant. By adulthood, *pcd* mice retain fewer than 1% of their Purkinje cells but display relatively mild motor dysfuction^154^. The reason for this plasticity and recovery may lie in the concept of cerebellar reserve, defined as the ability of the cerebellum to compensate for impaired cerebellar function, whether through intervention from extracerebellar regions or healthy regions of the cerebellum or from compensatory changes within the affected region itself^155^. Further investigation of the anatomical and physiological properties of the brain in mice that regain normal motor behavior after experiencing Purkinje cell loss-induced motor impairments would shed light on how certain individuals overcome motor dysfunction after injury or disease and provide insight into the mechanisms of cerebellar reserve and its potential for therapeutic interventions in neurodegenerative disease.

## Conclusion

The *PCP2^Cre^;ROSA26^lsl-DTR^* mouse represents an opportunity to study the acute effects of adult-onset Purkinje cell loss on cerebellar anatomy, function, and motor behavior by enabling cell-specific, temporally controlled cell death. Using this model, we have found that Purkinje cell loss causes a complex, combinatorial motor phenotype that can include ataxia, tremor, and dystonia, suggesting that these movement disorders may exist along a neurodegenerative spectrum. Furthermore, we have found that regions of the cerebellar cortex are differentially affected by neurodegeneration during distinct stages of the dynamic motor phenotype and that neurons in the interposed nucleus fire more irregularly in the context of ongoing Purkinje cell loss. This provides greater understanding of the anatomical and physiological mechanisms that contribute to neurodegenerative movement disorders, which may one day enable the development of therapies that target different and specific aspects of neurodegenerative disease.

## Acknowledgements

This work was supported by Baylor College of Medicine (BCM), Texas Children’s Hospital, the Jan and Dan Duncan Neurological Research Institute, the Raynor Cerebellum Project, and the National Institute of Neurological Disorders and Stroke (RVS: R01NS119301 and R01NS127435; SGD: F31NS129279). The work was also supported in part by the Eunice Kennedy Shriver National Institute of Child Health and Human Development of the National Institutes of Health (P50HD103555) for use of the Cell and Tissue Pathogenesis Core (the BCM IDDRC); the RNA In Situ Hybridization Core facility at BCM, which is supported by a Shared Instrumentation grant from the NIH (1S10OD016167) and the Eunice Kennedy Shriver National Institute Of Child Health & Human Development (P50HD103555); and the BCM Bioengineering Core. TEM processing and imaging was performed by Lita Duraine, certified electron microscopist, of the Duncan NRI TEM Core. Linda H. Kim received support from the Mahlon DeLong Young Investigator Award, funded by the Dystonia Medical Research Foundation (DMRF-PRF-2023-2), the 2026 Duncan NRI Zoghbi Scholar Award and the 2026 Duncan NRI Gala Sponsorship by the Petrello Family Foundation and Nabors Industries. Cheryl Brandenburg received support from the Simons Foundation (SFI-AN-AR-Fellow-00012389). Roy V. Sillitoe is supported by the Ting Tsung and Wei Fong Chao Foundation.

## METHODS

### Mouse lines

All experiments were performed according to a protocol approved by the Institutional Animal Care Use Committee (IACUC) of Baylor College of Medicine. Male and female adult mice between two and six months of age were studied. All mice were kept on a 14 hr/10 hr light/dark cycle. Genetic expression of *DTR* in Purkinje cells was achieved by crossing the *PCP2^Cre^* transgenic mouse line, also known as the *L7^Cre^* transgenic mouse line,^71^ to a mouse line that expresses a *DTR* allele, also known as *HBEGF*, behind a floxed-stop cassette targeted to the *ROSA26* locus (The Jackson Laboratory, strain #007900)^63,64^. We used standard genotyping protocols and primers for *Cre* as described previously^54,156^. For *DTR*, we used the following primers: oIMR8128 (5’-CATCAAGGAAACCCTGGACTACTG-3’), oIMR8545 (5’-AAAGTCGCTCTGAGTTGTTAT-3’), and oIMR8546 (5’-GGAGCGGGAGAAATGGATATG-3’).

### Administration of diphtheria toxin

Two types of diphtheria toxin were used in this study: D0564 from Sigma and #150 from List Labs. Mice received either three intraperitoneal injections of Sigma diphtheria toxin per day for five consecutive days (Fig. 5) or three intraperitoneal injections of List Labs diphtheria toxin per day for three consecutive days (Fig. 1-4 and 6). Sigma diphtheria toxin was dosed at either 15 ng toxin/g of body weight, 10 ng/g, or 5 ng/g. List Labs diphtheria toxin was dosed at 25 ng/g. Concentrations were achieved by diluting stock diphtheria toxin in 0.9% sterile saline. List Labs diphtheria toxin was stored in 150 μL aliquots at 20 μg/mL at −80°C. To preserve efficacy, List Labs diphtheria toxin was not left at room temperature for more than 10 minutes (aliquots were prepared and thawed on ice), and a freshly thawed aliquot was used for each injection. To administer a 25 ng/g dose, 1,050 μL sterile 0.9% saline was added to the aliquot to reach 2.5 ng/μL, and 10 μL of this final working solution was injected per g of body weight.

### Perfusion and sectioning

Mice were anesthetized by intraperitoneal injection of Avertin (2, 2, 2-Tribromoethanol; Sigma-Aldrich, #T4). Cardiac perfusion was performed with 0.1 M phosphate-buffered saline (PBS; pH 7.4), followed by 4% paraformaldehyde (4% PFA) diluted in PBS. Brains were dissected and post-fixed in 4% PFA at 4°C for at least 24 hr and no longer than two months, as longer post-fixation periods resulted in reduced tissue quality and poor antibody binding.

### Sectioning and free-floating tissue section immunohistochemistry

Brains were cryoprotected in sucrose solutions (10% sucrose in PBS, then 20% sucrose, then 30% sucrose) and embedded in Tissue-Tek O.C.T. compound (Sakura Finetek USA, #4583). Tissue sections were cut on a cryostat at a thickness of 40 μm and placed in PBS. Immunohistochemistry was performed as described previously^157^. Rabbit anti-calbindin (1:10,000; Swant, CB38) or mouse anti-calbindin (1:2,000; Sigma, C9848) was used to label Purkinje cells. Immunoreactive complexes were visualized with either 3,3’-diaminobenzidine tetrahydrochloride (DAB; 0.5 mg/mL; Sigma-Aldrich, D5905-50TAB), nickel-DAB (DAB Substrate Kit; Vector Labs, SK-4100), or anti-mouse or anti-rabbit secondary antibodies conjugated to fluorophores (1:1,500; Invitrogen). For DAB reactions, horseradish peroxidase (HRP)-conjugated goat anti-rabbit and goat anti-mouse secondary antibodies (diluted 1:200 in PBS; DAKO) were used to bind the primary antibodies. Antibody binding was revealed by incubating the tissue in the DAB solution, which was made by either dissolving a 10 mg DAB tablet in 40 mL PBS and 10 μL 30% H_2_O_2_ or using the DAB Substrate Kit. The DAB reaction was stopped with PBS when the optimal color intensity was reached.

After staining, tissue sections were placed on electrostatically coated glass slides. Tissue sections were coverslipped using either Cytoseal XYL (for DAB; Epredia, 8312-4) or FluoroGel with Tris buffer (for immunofluorescence; Electron Microscopy Sciences, #17985-10).

### Neutral Red

After tissue sections were placed on electrostatically coated glass slides, they were left to dry overnight. Then, slides were dipped briefly in distilled water before being immersed in 1% Neutral Red (Sigma; 5 g Neutral Red, 1.53 g sodium acetate, 600 μL acetic acid, 500 mL distilled H_2_0) for 30 min. Next, slides were subjected to an ethanol series (75%, 90%, and 100%) and xylene before being coverslipped with Cytoseal.

### Paraffin-embedded tissue section immunohistochemistry

Following perfusion with 4% PFA, brains were dehydrated with overnight incubations of 70% ethanol, 95% ethanol, 100% ethanol, and chloroform. Then, the tissue was transferred to plastic cassettes and immersed in two changes of paraffin (first for 18 hr, then for 2 hr) in a 65°C oven. The brain was covered in hot paraffin and left overnight at room temperature until the paraffin solidified. Paraffin-embedded brains were cut on a microtome into 6-μm sections, mounted onto slides in a warm water bath, and incubated overnight in a 65°C oven.

The next day, the slides were dewaxed in xylene for 10 min then hydrated through an ethanol series. The slides were washed with PBS, and then antigen retrieval was performed in a steamer for 10 min, plus 10 min in a water bath. Immunohistochemistry was performed as described in the previous section. Rabbit anti-Cre (1:200; Covance) was used to label Cre, and rabbit anti-HBEGF (1:50; Invitrogen) was used to label DTR.

### Microscopy

Images of stained tissue sections were captured with a Zeiss AxioCam MRm (fluorescence) camera mounted on a Zeiss Axio Imager.M2 microscope, a Leica DMC2900 (brightfield) camera mounted on a Leica DM4000 B LED microscope, or a Zeiss Axioscan.Z1. After imaging, the raw data was imported into Adobe Photoshop, which was used to correct brightness and contrast levels. TEM image processing is described below.

### Purkinje cell quantification

Four sagittal sections per mouse, which were immunostained for calbindin and stained with Neutral Red as described above, were selected for quantification and imaged. The sections included two midline sections separated by 240 μm and two hemisphere sections at the level of the dentate nucleus, separated by 240 μm. Images were imported into ImageJ, and all Purkinje cell somata in each lobule were counted manually using the Cell Counter plugin. The length of each lobule was measured by using the ImageJ line tool and measure function to trace along the Purkinje cell layer. The number of Purkinje cells per micron was calculated and converted to Purkinje cells per millimeter. To calculate the percentages of control, the number of Purkinje cells/mm in each lobule was averaged across mice in each behavioral group and divided by the average number of Purkinje cells/mm in the same lobule across control mice, then multiplied by 100 to convert from a decimal to a percentage. A linear mixed model with lobule as a fixed variable and mouse and tissue section as random variables was used to test for statistical significance, using the Benjamini and Hochberg method to control the False Discovery Rate (FDR).

### Transmission electron microscopy (TEM)

After transcardial perfusion of Ringer’s solution followed by modified Karnovski’s fixative (pH 7.4), sagittal sections of the cerebellum measuring 1–2 mm in thickness were prepared at room temperature. These sections were immersed in modified Karnovski’s fixative in 0.1 M sodium cacodylate buffer at pH 7.2 and rotated in scintillation vials for three days. On the third day, the tissue was processed inside a Ted Pella Bio Wave Vacuum Microwave on ice. Samples were fixed again, followed by 3x sodium cacodylate buffer rinses, post-fixed with 1% buffered osmium tetroxide, and rinsed with Millipore water three times. Samples were dehydrated with an ethanol series of 30% to 100% ethanol, followed by propylene oxide as a final dehydrant. The samples were gradually infiltrated with propylene oxide and Embed 812 resin, with several changes of pure resin under vacuum. Following overnight infiltration in pure resin on a rotator, the samples were embedded into regular Beem capsules and cured in an oven at 62°C for five days. After polymerization, the embedded samples were sectioned at 50 nm and stained with 1% uranyl acetate for 15 minutes, followed by lead citrate for two minutes. TEM imaging was performed using a JEOL JEM 1010 transmission electron microscope with an AMT XR-16 mid-mount 16 mega-pixel digital camera. Adjustments to image brightness, contrast, and smoothing were performed using ImageJ and Adobe Photoshop software. “N” refers to the number of mice sampled. “n” refers to the number of samples processed per mouse.

### Footprinting

The gait characteristics of mice pre- and post-diphtheria toxin injection were assessed using the footprinting assay as described previously^158,156^. In brief, the paws of the mice were coated with nontoxic paint. The mice were then allowed to walk along a 50 cm-long, 10 cm-wide tunnel into a dark, enclosed space. Each mouse had three trials pre-diphtheria toxin and post-diphtheria toxin, and a fresh sheet of white paper was placed on the floor of the tunnel for each trial. Stride, sway, and stance for each trial were measured as described previously^158,156^, and the averages for each mouse were used. A repeated measures two-way ANOVA followed by Sidak multiple comparisons test was performed.

### Surgery

We have previously described our general surgical techniques in detail^159^. In brief, mice were given preemptive analgesics (buprenorphine and meloxicam), with continued applications provided as part of the post-operative procedures. Anesthesia was induced and maintained with isoflurane gas. A dental drill was used to make a craniotomy about 2 mm in diameter over the interposed nucleus (6.4 mm posterior and 1.3 mm lateral to bregma). A custom 3D-printed chamber was placed around the craniotomy and filled with antibiotic ointment, and the chamber was closed with a silicone cap. A headplate was affixed over bregma to stabilize the mouse’s head during recordings. The chamber and headplate were secured using C and B Metabond Adhesive Luting Cement (Parkell, Edgewood, NY, USA) followed by a layer of dental cement (A-M Systems, Sequim, WA, USA; dental cement powder #525000 and solvent #526000). Mice were allowed to recover from surgery for three days before recordings.

### Awake head-fixed recordings

We performed in vivo, awake electrophysiology recordings according to experimental procedures detailed in our previous publications^159,160^. In brief, we placed mice on a rotating wheel and stabilized their heads by screwing the implanted headplates to the recording rig. We removed the antibiotic ointment from the recording chamber and replaced it with sterile saline solution. We measured the coordinates of bregma to determine the coordinates where the electrode would penetrate the surface of the cerebellum. We used tungsten electrodes (2–8 MΩ, Thomas Recording) attached to a preamplifier head stage (NPI Electronic instruments) for our recordings. The position of the recording electrode was controlled using a motorized micromanipulator (MP-255; Sutter Instrument Co). Neural signals were amplified and bandpass filtered (0.3–13 kHz) using an ELC-03XS amplifier (NPI Electronics) before being digitized using a CED board. All signals were recorded using Spike2 software (CED). Neurons were classified as cerebellar nuclei cells if they were between 1.6 and 3.9 mm from the surface, did not exhibit complex spikes, and occurred in a cluster no greater than 1 mm in depth between the first and the last cell recorded.

### Spike sorting and analyses

Electrophysiological recordings were spike sorted using Spike2 software. In our final analyses, we only included cerebellar nuclei cell recordings with good signal-to-noise ratio and a recording duration of 30 seconds. Data from the recordings were imported to and analyzed in MATLAB using custom code. Four firing parameters were analyzed: firing rate, CV, CV2, and ISI_>100._ We defined firing rate as the number of spikes over the total time analyzed (spikes/s). CV was measured as the standard deviation of the interspike interval (ISI) divided by the mean ISI and CV2 as mean(2*|ISI_n_ − ISI_n−1_|/(ISI_n_ + ISI_n−1_)) ^79^. ISI_>100_ was defined as the percentage of interspike intervals in the analyzed spike train that were longer than 100 ms. Bar graphs were generated using GraphPad Prism. Differences in firing parameters between groups were tested for statistical significance with the Kruskal-Wallis test followed by Dunn’s multiple comparisons test. To classify cells as control-like or abnormal, the minimum and maximum values for firing rate, CV, CV2, and ISI_>100_ in the cells recorded from control mice were identified. Recordings from *PCP2^Cre^;ROSA26^lsl-DTR^* mice in which all four firing parameters fell within the ranges of control cells were classified as “control-like,” and recordings in which three or fewer firing parameters fell within the control range were classified as “abnormal”.

---

**Supplementary Figure 1: The *PCP2^Cre^;ROSA26^lsl-DTR^* mouse model expresses Cre and DTR specifically in Purkinje cells.** A) Whole-brain sagittal section from an *PCP2^Cre^;ROSA26^lsl-DTR^* mouse, immunostained for calbindin (green) and Cre (magenta). Scale bar = 500 μm. B) Sagittal sections of the cerebellum from a *ROSA26^lsl-DTR^* mouse and an *PCP2^Cre^;ROSA26^lsl-DTR^* mouse, immunostained for Cre (magenta) and DTR (grayscale). Scale bar = 500 μm. N = 3 mice, n = 9 tissue sections.

**Supplementary Figure 2: No significant difference in cerebellar nuclei neuron firing rate or CV2 compared to controls in adult-onset Purkinje cell degeneration in mice.** A-B) Firing rate (A) and CV2 (B) of cells recorded from control mice and *PCP2^Cre^;ROSA26^lsl-DTR^* mice, grouped by motor impairment. Control: N = 3, n = 31; ataxia: N = 2, n = 18; ataxia + tremor: N = 2, n = 14; ataxia + dystonia: N = 2, n = 15; ataxia + tremor + dystonia: N = 5, n = 41. Total Ns: Control: N = 3, n = 31; Experimental: N = 11, n = 88. FR = firing rate (spikes/s). All comparisons p > 0.05.

Video 1: *PCP2^Cre^;ROSA26^lsl-DTR^* mouse with ataxia. The mouse displays unsteady gait and dysmetria.

**Video 2: *PCP2^Cre^;ROSA26^lsl-DTR^* mouse with tremor.** The mouse displays intention tremor in the front paws when stepping forward.

**Video 3: *PCP2^Cre^;ROSA26^lsl-DTR^* mouse with tremor.** The mouse displays action tremor of the head and body.

**Video 4: *PCP2^Cre^;ROSA26^lsl-DTR^* mouse with dystonia.** The mouse displays dystonia of the hind limbs and abnormal twisting of the body.

## Contributions

SGD, AMB, and RVS designed the experiments. SGD, AMB, LHK, LD, TL, and CB performed experiments. SGD, AMB, LHK, JMY, and RVS performed data analysis. SGD, AMB, and RVS wrote and edited the paper with additional edits by LHK and CB.

## Notes

### Competing Interest Statement

The authors have declared no competing interest.

