## Supplementary figures and images for "Adult-onset Purkinje cell degeneration drives progressive ataxia, tremor, and dystonia with regional vulnerability in mice"

### Supplementary Figure 1

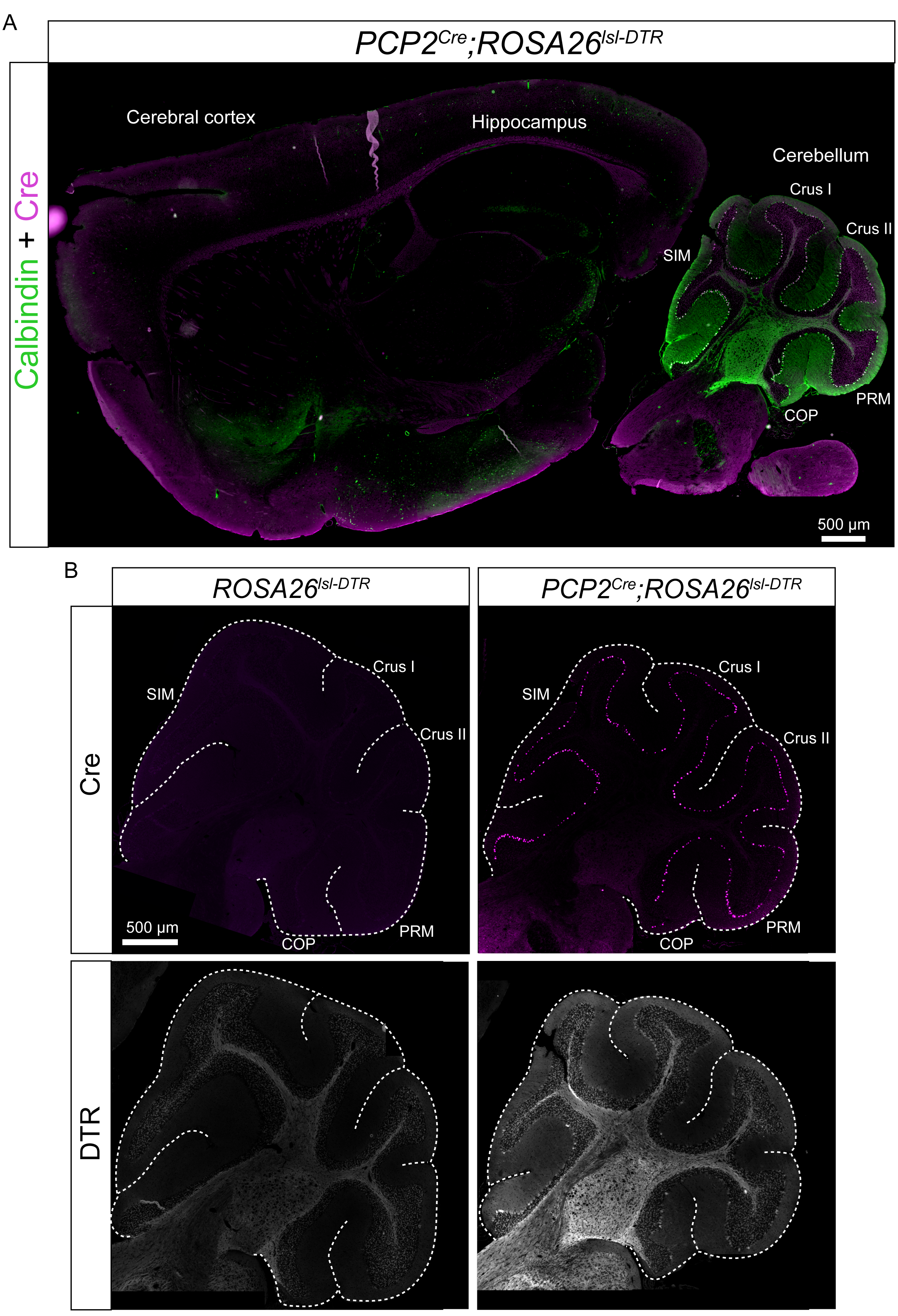

### Supplementary Figure 2

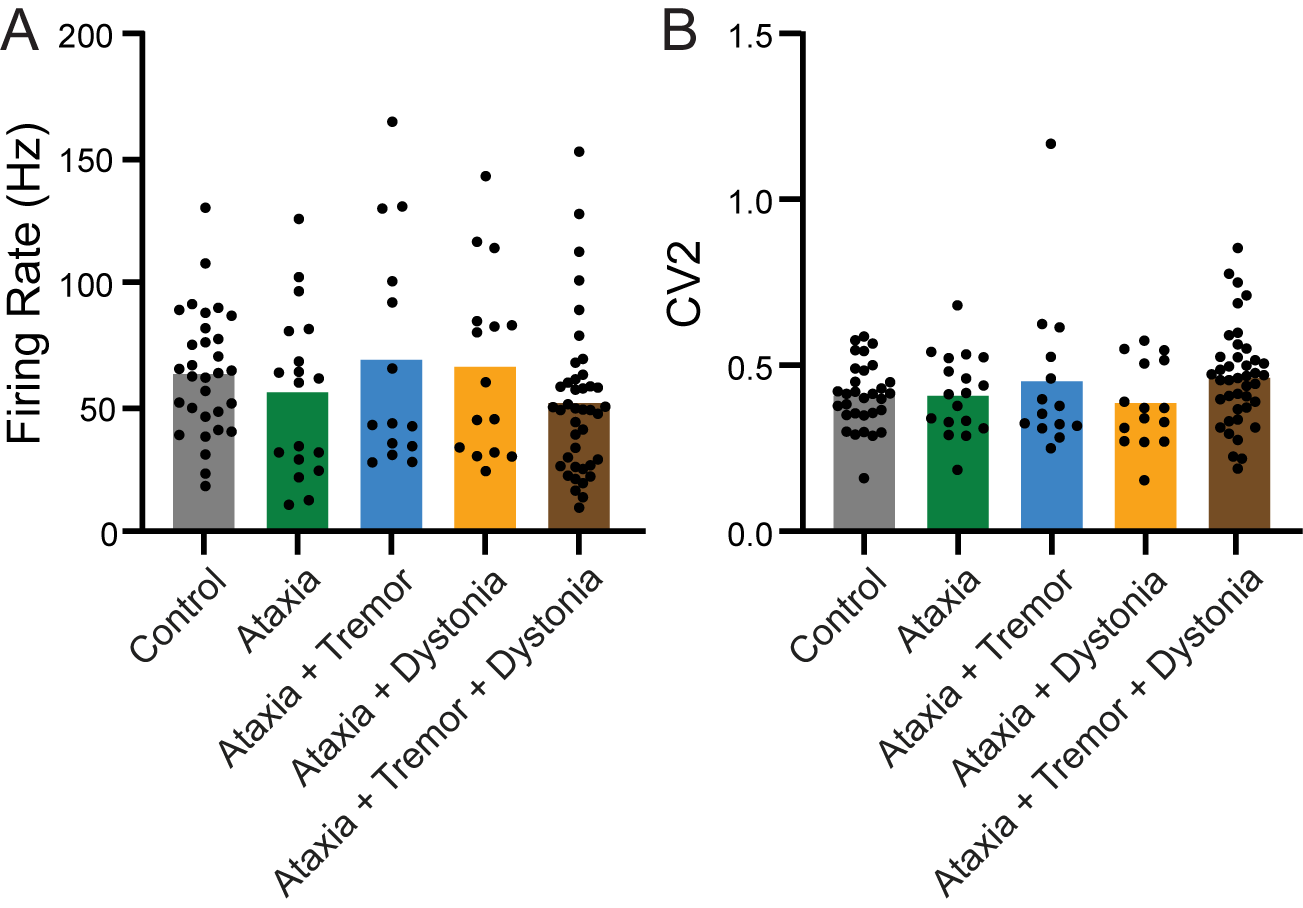
